# Intra- and Cross-species Chimeras with Integrated Neural Networks

**DOI:** 10.64898/2026.12.20.775607

**Authors:** Tigran P. Norekian, Leonid L. Moroz

## Abstract

Natural formation of chimeric organisms is rare,^1^ and cross-species natural free-living animal chimeras have not been observed. Here, we show that representatives of five diverse ctenophore species can rapidly (within 1-3 days) fuse to form viable intraspecies and cross-species chimeras that exhibit rapid wound healing, neural connectivity among contributing individuals, and restored behavioral coordination in a novel unified organism. These results indicate that ctenophores, as the earliest-branching metazoan lineages, have reduced allorecognition, enhanced phenotypic plasticity, and high adaptive potential across immune and other integrative systems that control morphogenesis. These unique features may be ancestral traits of ctenophores and of the enigmatic Urmetazoan, a common ancestor of all animals.

## Introduction

Ctenophores (or comb jellies) are the descendants of the earliest surviving animal lineage, sister to the rest of Metazoa^2,3^ and have independently evolved neuromuscular systems, mesoderm, and a through-gut.^4-6^ Most of the 186 formally described ctenophore species^7^ are pelagic, fragile marine organisms with high regenerative capacity^8-12^. Here, we show that ctenophores, <u>as a phylum</u>, have another unique feature: reduced allorecognition, which allows two or more animals to merge and form viable chimeras with integrated neural circuits and coordinated behaviors.

In the 1930s, Coonfield^13,14^ conducted fusion experiments with *Mnemiopsis leidyi*, the most abundant Atlantic ctenophore. Some of Coonfield’s experiments were recently repeated to confirm that two *Mnemiopsis* individuals can fuse after physical contact^15^, including merging meridional canals (an internal transport system for gametes, nutrients, and signaling molecules) and coordinating feeding-lobe contractions. We asked how broadly fusion capabilities extend across the Ctenophora phylum and whether *Mnemiopsis* is the only species with such unique traits. More importantly, do neural nets from different individuals also fuse, and is direct neural connectivity established between the neural systems of chimeric animals?

Here, we show that, in addition to *Mnemiopsis*, representatives of five other ctenophore genera (*Bolinopsis microptera, Pleurobrachia bachei, Beroe abyssicola, Hormiphora californensis*, and *Mertensiida sp*.) produce viable chimeric animals, including **cross-genera chimeras** (Fig.1). We also demonstrate that fusion results in full morphophysiological integration, forming a single unified subepithelial neural network within 2-3 days (Fig.2).

**Figure 1.**
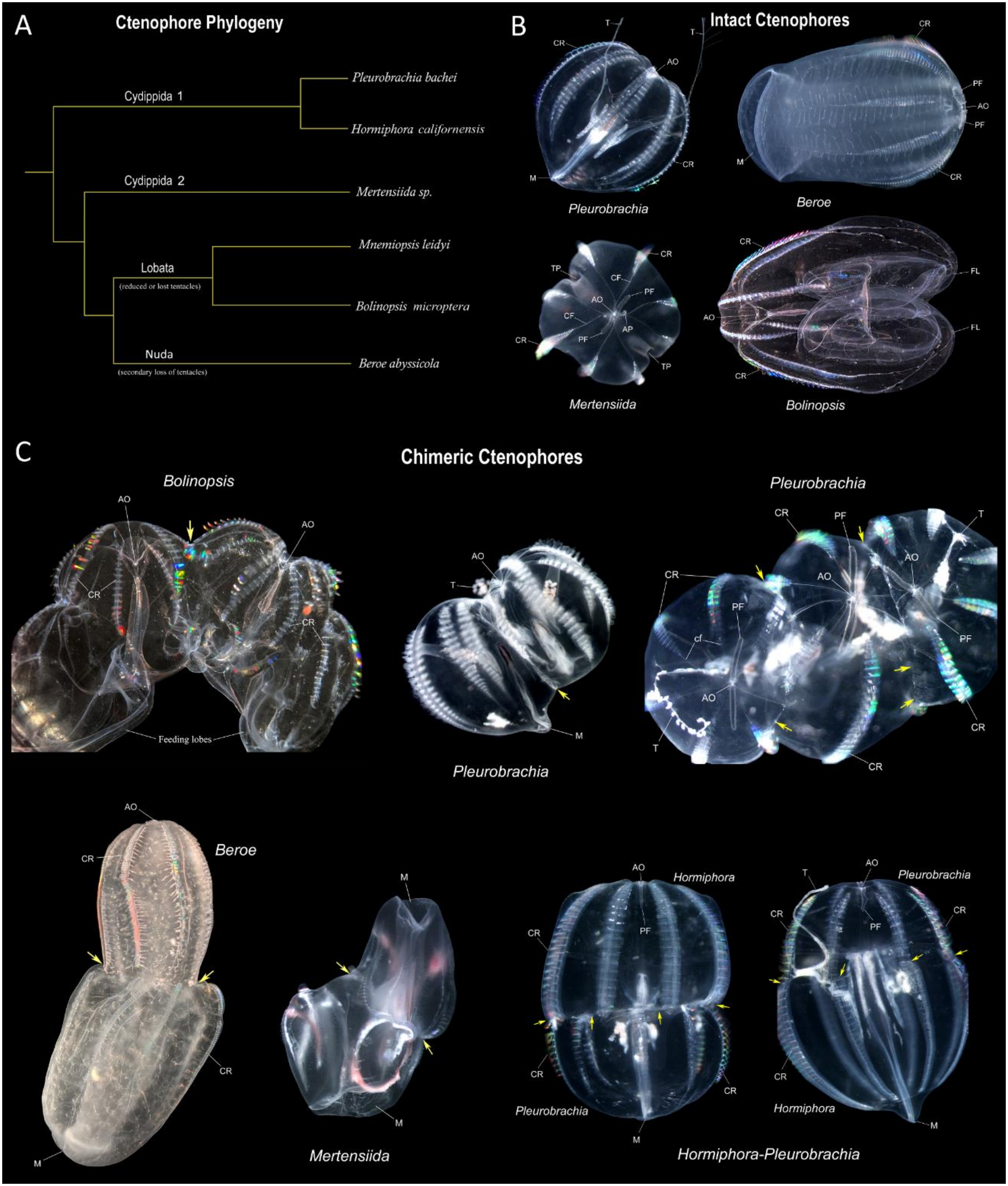
Making chimeric ctenophores. **A** - Phylogenetic relationships between ctenophore species used in this study. **B** - Photos of live intact animals. **C** - Chimeras formed by fusing the same-species ctenophores and cross-species chimeras: *Bolinopsis* chimera from two contributing animals with aboral organs facing the same direction; *Pleurobrachia* chimera from two animals; *Pleurobrachia* chimera consisting of three individual animals with three aboral organs (=‘elementary brains’); *Beroe* elongated chimera formed by fusing most of the donor animals and removing only small sections of tissue from the aboral side of one donor and from the mouth side of the other; *Mertensiida* chimera from two animals with two mouths facing opposite directions; and two cross-species chimeras between *Hormiphora* and *Pleurobrachia*, one with a *Hormiphora* aboral half and *Pleurobrachia* mouth half, while the second is with *Pleurobrachia* aboral half and *Hormiphora* mouth half. Yellow arrows indicate the fusion sites. Abbreviations: *AO* – aboral organ; *AP* – anal pore; *CF* – ciliated furrows; CR – comb row; *FL* – feeding lobes; *M* – mouth; *PF* – polar field; *T* – tentacles; *TP* – tentacle pocket.

**Figure 2.**
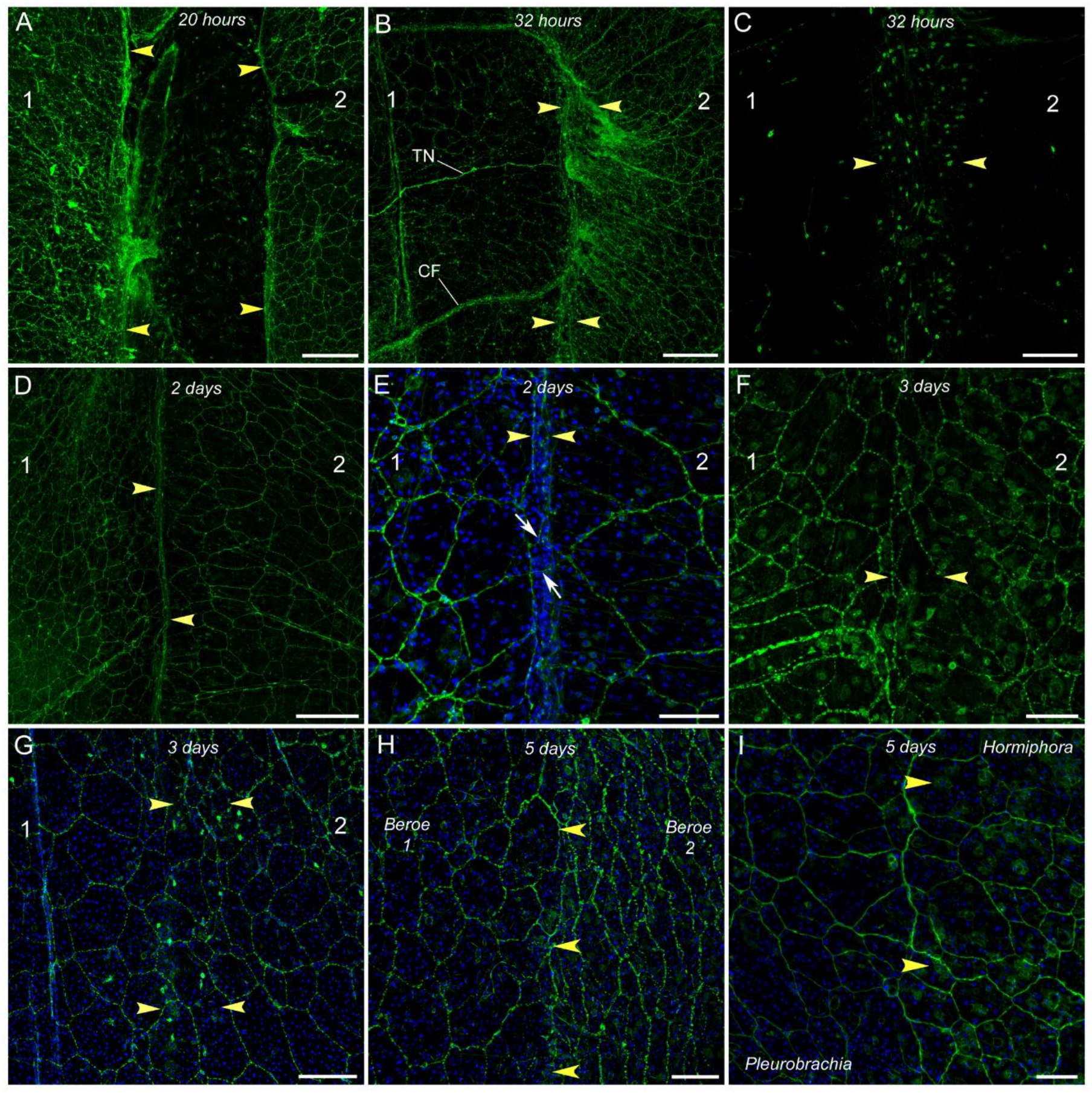
The fusion of neural systems in the chimeric animals. (neural elements are labeled with tubulin antibody in green): *Pleurobrachia* chimeras 20 hours (A), 32 hours (B, C), two days (D, E) and three days (F, G) after dissection; *Beroe* (H) and cross-species *Hormiphora-Pleurobrachia* (I) chimeras are 5 days after dissection. **A** – The mesogleal fusion in *Pleurobrachia* develops first and is evident by the end of the first day, 16-20 hours after dissection. At that time, the epithelial layers are not fused, and a separating cleft exists between the epithelia of two animals (yellow arrowheads indicate the edges of epithelial layers). Fused mesogleal tissue with tubulin-labeled neuron-like cells is visible between the epithelial layers. **B** – Epithelial wound healing in *Pleurobrachia* is observed only on the second day, 28-32 hours after dissection, with a rough fusion scar on the surface (a prominent fusion scar is indicated by yellow arrowheads) dividing the polygonal subepithelial neural networks of the two merged animals. **C** – The mesogleal tissue below the fusion scar at that time is completely integrated but shows a much higher density of mesogleal cells compared to the neighboring areas (N=12 preparations from 6 chimeras). This is an optical section below the fusion scar (outlined by yellow arrowheads). Note the increased density of tubulin-ir mesogleal neural-like cells along the fusion line. **D** – The fusion scar disappears two days after dissection, with subepithelial polygonal neural networks from the two merged animals connecting (N=16 preparations from 8 chimeras). Yellow arrowheads outline the fusion area. **E** – Higher magnification shows neural processes (white arrows), which cross the fusion area and connect two polygonal neural networks of the two merged animals (N=12). **F** – Three days after dissection, the subepithelial neural networks of the two merged animals are clearly connected and restore the continuity of the polygonal structure across the fusion area (N=18). Yellow arrowheads outline the fusion area, which is now difficult to recognize. **G** – Higher magnification of the fusion area (yellow arrowheads). The polygonal structure of a subepithelial neural network across the fusion between the two merged animals is continuous, and the epithelial integrity is completely restored. **H** - Subepithelial polygonal neural network in the fusion area of a 5-day-old *Beroe* chimera. The polygonal subepithelial neural network in the fusion area is fully integrated (N=5). **I** – Polygonal neural networks in the cross-species *Hormiphora-Pleurobrachia* chimera fixed 5 days after fusion started. The subepithelial neural networks from the two merged animals show complete morphological integration, with no observable interruption or separation of their polygonal structures across the fusion area (N=6). Yellow arrowheads indicate the fusion location. Abbreviation: *CF* – ciliated furrow; *TN* – tentacular nerve. Scale bars: A, B, D - 200 µm; C, F, G, H - 100 µm; E, I - 50 µm.

## Results

We began by fusing *Bolinopsis microptera*, a lobate sister to *Mnemiopsis*. We created 28 chimeric animals in three configurations: (*a*) placing animals side-by-side with aboral organs facing the same direction (Fig. 1C, Movie_S1); (*b*) rotating animals ∼180° to produce a chimera with aboral organs facing opposite directions; (*c*) merging aboral “cups” (which included aboral organs and chemosensory polar fields) from two different animals, essentially grafting the aboral area from one *Bolinopsis* to another. Fusion in *Bolinopsis* occurred within 12 hours. The wounds closed, and the contributing animals were firmly attached. By 20-24 hours, the wounds of chimeric animals were fully healed, with no visible fusion scar on the surface, and they had two healthy digestive tracts and aboral organs.

*Pleurobrachia bachei* lacks the robust regenerative abilities of *Bolinopsis* and *Mnemiopsis*, yet we achieved complete fusion in all 78 experiments, without exception (Fig. 1C, Movie_S2). However, in *Pleurobrachia*, fusion occurred more slowly than in *Bolinopsis*. We observed extensive mesoglea fusion 16-20 hours after dissection; epithelial wound healing occurred 28-32 hours after dissection, with notable scarring at the merging site. Complete epithelial healing with a smooth tissue transition between two animals was evident only 2-3 days after dissection. We created virtually all possible combinations of fusion and grafting of different parts in *Pleurobrachia*, including chimeras made from three animals in different orientations (Fig. 1C, Movie_S3) and even five individuals fused together (Movie_S4).

Fusions in *Beroe abyssicola* and *Mertensiida* sp. were also successful overall but were constrained by their highly developed muscular organization, in which powerful muscle contractions at the injury site frequently prevented chimera formation. Fusion of two individuals requires prolonged (several hours) close physical contact between two wound surfaces without movement. Successful fusion occurred in about a third of experiments and was completed within 2-3 days (Fig. 1C). Chimeras survived 10-14 days, as did intact animals under the same conditions.

Finally, we successfully fused individual animals from <u>different genera</u> to create cross-species *Hormiphora-Pleurobrachia* chimeras. *Hormiphora californensis* belongs to the same Cydippida family as *Pleurobrachia* and has the same body architecture but is significantly larger. All our experiments to make *Hormiphora-Pleurobrachia* chimeras were successful, with no tissue rejection (N=6; Fig. 1C). The fusion timeline was similar to that of intraspecies *Pleurobrachia* chimeras, with full healing occurring on day 2 or 3 after dissection. *Hormiphora-Pleurobrachia* chimeras swam actively for up to two weeks (days 5-to-14 of observation), demonstrating the spectrum of normal behavioral repertoire of a cydippid ctenophore (Movie_S5).

To test cross-species fusion in phylogenetically more distant ctenophores, we used *Bolinopsis* and *Pleurobrachia*. Attempts to create viable *Bolinopsis-Pleurobrachia* chimeras were unsuccessful. We merged the aboral half of *Bolinopsis* with the aboral (or mouth) half of *Pleurobrachia* (N=14). On the first day after dissection, the two parts (one from *Bolinopsis* and one from *Pleurobrachia*) adhered, showing clear tissue fusion. However, on the second day, the fusion area began to shrink as both halves actively closed their wound surfaces, and by day three they had separated. This suggests that more distantly related species, with different body plans and tissue densities, such as *Pleurobrachia* and *Bolinopsis*, do not maintain viable fusion beyond day two, with their tissues presumably rejecting each other.

Do the contributing animals in a chimera establish direct neural connections and integrate their neural networks into a single functional system? The brief answer is “yes.” Within 3 days after fusion, *Pleurobrachia* and *Beroe* intraspecies chimeras, as well as *Hormiphora-Pleurobrachia* cross-species chimeras, established structural and functional integrity, forming unified polygonal neural networks without noticeable morphological separation between the contributing animals (Fig. 2; we used anti-tubulin immunolabeling to visualize these neural elements).

We observed epithelial wound closure in *Pleurobrachia* 28-32 hours after dissection, marked by a recognizable fusion scar and a higher density of mesogleal neural-like cells along the fusion site, suggesting their involvement in regeneration (Fig. 2). As the scar disappeared two days after dissection, individual neural fibers began crossing the injury site and connecting the polygonal subepithelial neural networks of two contributing animals (N=12; Fig. 2E). Morphological integration in chimeras was complete three days after dissection, establishing unbroken continuity of polygonal neural nets across the fusion site (N=18; Fig. 2F,G). The only way to identify where the fusion occurred was to look for morphological disruptions of other structures, such as ciliated furrows or comb rows. The thin body-wall muscle fibers did not connect contributing animals by day 3. An increased density of mesogleal cells persisted along the fusion site, though it was less prominent than on day one (N=6; Fig. 2C).

*Beroe* chimeras followed the same neural net fusion pattern and achieved network integration 3-5 days after dissection (N=5; Fig. 2H). Similarly, cross-species *Hormiphora-Pleurobrachia* chimeras achieved structural neural fusion within 5 days. Subepithelial neural nets are similar in both species, and we observed a seamless, uninterrupted transition between networks that preserved their continuous polygonal architecture across the injury site (N=6; Fig. 2I), suggesting complete fusion. The only way to distinguish *Hormiphora* tissue from *Pleurobrachia* tissue was the higher density of large secretory cells in *Hormiphora*, which were weakly labeled by tubulin antibodies (Fig. 2I).

The time course of morphological neural integration correlated with the *de novo* establishment of behavioral coordination between contributing animals and formation of a single functioning system. Within the first 16-28 hours after surgery, *Pleurobrachia* and *Bolinopsis* chimeras either remained motionless on the bottom of the aquarium or spun around the axis between the contributing animals, with tentacles frequently entangled (N=18; Movies_S6,8). In contrast, 2-day-old *Pleurobrachia* chimeras stopped spinning, restored spatial orientation in the water column (without significant directional movement), and maintained fully extended tentacles (Movie_S7). Three days after surgery, chimeras behaved like a single intact *Pleurobrachia* (N=18), exhibiting directional swimming, coordinated tentacle movements, and feeding behavior (Movie_S2,9). Tentacle movements were synchronized; all four tentacles could withdraw simultaneously, either spontaneously or in response to mechanical stimulation. The chimeras displayed vertical migrations and episodes of circling movements characteristic of adult *Pleurobrachia*. Such directional swimming did not occur during the first 2 days after surgery. In sum, the timeline of behavioral changes in *Pleurobrachia* chimeras from uncoordinated spinning/’resting’ (1-day-old) to coordinated swimming as a single unitary animal (3-day-old) corresponds to the timeline of neural system integration.

## Discussion

All studied ctenophore species showed reduced allorecognition, enabling a broad range of grafting and fusion experiments and producing chimeric animals, now documented in six ctenophore genera (*Mnemiopsis*^13-15^, *Bolinopsis, Pleurobrachia, Hormiphora, Beroe*, and *Mertensiida*). These broader taxonomic occurrences suggest that this trait may have been present in the common ctenophore ancestor, although parallel origins of extensive regenerative potential across different lineages cannot be ruled out. Given the lack of recognized stem cells^12^ and the evidence for reverse development in ctenophores^16^, more comparative physiological studies are needed.

The molecular mechanisms underlying such experimental chimerism remain unknown; immune and neural signaling can be co-opted, along with universally shared regeneration toolkits^8-10,15^. Ctenophores likely recruit both synaptic and non-synaptic communication^17^ mechanisms to establish morphological and functional continuity among fused individuals, using diverse peptides and small signaling molecules associated with injury^18^ (e.g., glutamate, glycine, ATP, NO). Self-recognition, adhesive molecules can also act as cross-organism fusion signals (including a possible formation of syncytial nets with fused plasma membranes of neurites between adults, as in larvae^19^).

A key player might be enigmatic mesogleal cells that appear to migrate to the fusion area, exchange signaling molecules, and/or divide to produce new cells required for fusion and injury healing. It is also possible that some differentiated cells at the dissected edge of the body wall can transition into a less differentiated, mesogleal-like state and serve as multifunctional building blocks, supporting ultra-fast regeneration and wound healing. In this scenario, some cells at the injury site dissociate and transdifferentiate into amoeboid-like cells that resemble mesogleal cells in morphology and molecular characteristics (these cells are distinctly labeled with both tubulin IR and phalloidin).

We hypothesize that sustained injury triggers rewiring of homeostatic mechanisms that could contribute to the evolution of multicellularity, in which systemic stress responses^20-22^ catalyze animal innovations, including mechanisms of chimerism. Under this scenario, the still-elusive operation of ctenophore immune systems^5,23^ retains ancestral features relevant to the origin of animal multicellularity and the physiological architecture of the Urmetazoan (the common ancestor of all animals), facilitating coloniality and expanding the adaptive space for early diversification of metazoan body plans. In these processes, volume signaling and chemoconnectomics^6,24^ of fusion, which reflect the ‘collective intelligence of cells’^25^, serve as the foundation for morphological and functional homeostasis.

## Materials and Methods

Animals were collected in the Northwestern Pacific and kept individually under constant seawater conditions. Initial microsurgeries were also performed individually, and results were assessed morphologically using immunohistochemistry and behavioral assays. Morphometric variations were monitored every day over two weeks. Further details are in *SI Appendix*.

## Acknowledgments

This work was supported by the National Science Foundation grant (IOS-2341882) and National Institutes of Health grant (5R01NS11449) to LLM.

## Author Contributions

L.L.M. and T.P.N. designed research; T.P.N. and L.L.M. performed research; T.P.N. and L.L.M. analyzed data; and L.L.M. and T.P.N. wrote the paper.

## Supporting Information

## SI Appendix

### Supporting Information Text

#### Procedures for Making Chimeras

Adult *Bolinopsis microptera* (2-4 cm), *Beroe abyssicola* (2-4 cm), *Pleurobrachia bachei* (1-1.5 cm), *Hormiphora californensis* and *Mertensiidae* sp. (undescribed species) were collected from the dock at Friday Harbor Laboratories (University of Washington, USA) and maintained in seawater tanks with running seawater. For fusion experiments, we transferred two similarly sized *Bolinopsis* individuals into a Sylgard-coated Petri dish with high magnesium (0.1 M) seawater. We then cut a portion of the body from each animal on one side. We used metal insect pins to push the animals together, with the cut surfaces facing each other. We then rinsed the Petri dish with filtered fresh seawater. After an hour, when the animals began to fuse, we transferred the Petri dishes to a refrigerator (5°C) or a seawater tank with running seawater (9°C) for 12-20 hours. The animals fused the next day completely and were transferred to a clean glass dish for photography under a dissecting microscope using an AmScope camera or a smartphone camera. We performed similar experiments with *Pleurobrachia*; the only difference was the timeline, as regeneration was significantly slower in this species. After 12-16 hours in the refrigerator, when fusion began, we removed the metal pins and released the animals into the seawater tank to allow full healing and fusion before final imaging. We used a similar time frame for *Beroe* and *Mertensiida*. In *Pleurobrachia*, in addition to two-animal chimeras, we also created 3- and 5-animal chimeras. For this purpose, we cut the body wall of some animals on both sides facing other individuals. For cross-species *Hormiphora-Pleurobrachia* chimeras, we used the largest *Pleurobrachia* that could be collected (about 2 cm) and smaller available *Hormiphora* (2-2.5 cm). *Hormiphora* is significantly larger than *Pleurobrachia* but has very similar cydippid body architecture.

#### Immunolabeling and Phalloidin

To visualize the neural system, we used α-tubulin antibodies (Bio-Rad; Rat Anti Tubulin Alpha tyrosinated, monoclonal; Catalog# MCA77G RRID: AB_325003) according to the following protocol.^26-30^ Adult *Bolinopsis*, due to its highly fragile, gelatinous texture, almost completely disintegrates during fixation and is therefore not very reliable for immunohistochemical studies. Most of the immunolabeling experiments have been done on *Pleurobrachia* chimeras, as well as on some *Beroe* and *Hormiphora-Pleurobrachia* chimeras. The entire *Pleurobrachia* chimeras (or *Beroe* and *Hormiphora-Pleurobrachia* chimeras) were fixed overnight in 4% paraformaldehyde in 0.1 M PBS (phosphate-buffered saline; pH=7.4) in a refrigerator for 12 hours and then washed for 8-12 hours using multiple PBS rinses. Then, the fixed animals were dissected into 2-4 smaller pieces, with the fusion areas centered in the field of view. The samples were incubated for 12 hours in a blocking solution of 6% goat serum in PBS, then for 48 hours with primary anti-tubulin antibodies (Bio-Rad) diluted in blocking solution at a final dilution of 1:100 in a refrigerator at 5 °C. Following a series of PBS washes for 12 hours, the samples were incubated for 24 hours with secondary goat anti-rat IgG antibodies (Alexa Fluor 488 conjugated, ThermoFisher; Catalog# A11006 RRID: AB_141373) at a final dilution of 1:80 and then washed in a series of PBS rinses for 12 hours. To label the muscle fibers, we used the well-known marker phalloidin,^31^ which binds to F-actin. The fixed tissues were incubated in phalloidin solution in PBS for 12 hours at a final dilution 1:100 and then washed in several PBS rinses for 12-20 hours. To stain the nuclei, the preparations were mounted in Antifade Mounting Medium with DAPI (Vectashield; Catalog# H-2000) on glass microscope slides. The slides were viewed and photographed using a Nikon Microscope Eclipse E800 using standard TRITC and FITC filters and Nikon C1 laser scanning confocal microscope.

#### Summary of ctenophore species used in this study

##### *Pleurobrachia bachei* chimeras

We achieved a complete fusion in all *Pleurobrachia* experiments without failure (N=78). Fusion developed more slowly than in *Bolinopsis*: extensive mesoglea fusion occurred 16-20 hours after dissection, whereas epithelial wound healing occurred only 28-32 hours after dissection, and a smooth transition of tissue between the two animals became apparent only after 2 days. We used various fusion configurations in *Pleurobrachia* (see the main text and extended data). The main group retained their aboral organs and digestive tracts, and the resulting chimeras had two aboral organs and two digestive tracts. We also created chimeras from three individual animals, with three aboral organs and three mouths, and, four times, chimeras from 5 animals. 168 animals; 78 chimeras; all successful

##### Hormiphora-Pleurobrachia chimeras

*Hormiphora californensis* is another species in the Cydippidae family that is significantly larger than *Pleurobrachia* but shares the same body architecture. It also occurred at the same location, but only for a few days in spring. All eight experiments to create cross-species chimeras between *Hormiphora* and *Pleurobrachia* were successful. We formed chimeras with a *Pleurobrachia* aboral half and a *Hormiphora* mouth half, or a *Pleurobrachia* mouth half and a *Hormiphora* aboral half. The fusion timeline was similar to that of intraspecies *Pleurobrachia* chimeras, with full healing occurring on day 2 or 3 after dissection. 8 animals; 8 cross-species chimeras; all successful

##### *Bolinopsis microptera* chimeras

We repeatedly and successfully formed fused chimeric *Bolinopsis* entities in different types of fusion configurations (N=32 chimeras; 8 failed attempts). In the first and main group, we preserved the same axis configuration, placing contributing animals side-by-side with aboral organs facing the same direction. In the second group, we rotated animals ∼180° to produce chimeras with aboral organs facing opposite directions. Fusion occurred within 12 hours; the wounds closed, and the two animals became firmly attached. 80 animals; 32 chimeras; 8 failed attempts

##### *Mertensiida* chimeras

It is also a rare species. We achieved fusion and produced viable chimeras in three of 12 attempts. As in *Beroe*, muscular contractions and rapid wound closure prevented effective fusion in many cases. Apparently, fusion requires prolonged (several hours) close contact between two wound surfaces. 24 animals; 3 chimeras; 8 failed attempts

##### Beroe abyssicola chimeras

*Beroe* is less abundant than *Pleurobrachia* and *Bolinopsis* at these locations, so we captured them only during brief intervals in April and May. We formed chimeras by removing tissue from the aboral side of one donor and the oral side of the other, then fusing the remaining donor animals. The fusion rate was similar to that of *Pleurobrachia*. Of 17 attempts, we created 6 chimeras. Persistent body-wall muscle contractions were the primary cause of failure: *Beroe*’s muscular contractions facilitated wound closure, often leaving too little time for stable mesogleal contact to initiate fusion. 34 animals; 6 chimeras; 11 failed attempts

## Supplemental Videos

**Movie S1. *Bolinopsis* chimera from two animals fused in aboral-to-aboral orientation** (1 day recovery). Tactile stimulation of one feeding lobe in *Bolinopsis* chimera causes contraction in the other feeding lobe. Chimeras swam in a seawater tank from day 1 for up to two weeks (the same period the intact *Bolinopsis* survived). Animals fused in the aboral-to-aboral orientation showed the same swimming behavior and basic coordination as intact *Bolinopsis*. They could swim forward, reverse to swim backward, and turn. In response to a touch stimulus to one animal, both contributing animals showed a short-latency, simultaneous contraction, mostly in their feeding-lobe areas (N=26). Animals fused in the reversed position (aboral-to-mouth) also swam. However, they did not move as fast as the aboral-to-aboral chimeras, and their locomotion appeared less coordinated. They also showed a unified response to a tactile stimulus – a single touch of one feeding lobe caused a short-latency contraction of lobes in both fused animals (N=9).

**Movie S2. *Pleurobrachia* chimera formed by fusing two animals in aboral-to-aboral and mouth-to-mouth orientations (**3-day-old; note that the chimera has four individual tentacles). Chimeras that retained their mouths and tentacles in aboral-to-aboral orientation survived for up to 2 weeks. Across all fusion variations, *Pleurobrachia* chimeras moved actively in the seawater tank, with constant ciliary beating. They showed a variety of basic behavioral patterns characteristic of intact animals, such as directional movements and simultaneous contractions of tentacles from different fused animals.

**Movie S3. 3-day-old *Pleurobrachia* chimera, created by fusing three individual animals in an aboral-to-aboral, mouth-to-mouth orientation**. The triple *Pleurobrachia* chimera turns and moves in a well-coordinated manner as a single organism.

**Movie S4. Large *Pleurobrachia* chimera created from 5 individual animals** (3-day-old).

**Movie S5. Cross-species chimera composed of the *Hormiphora* oral half** (top) **and the *Pleurobrachia* aboral half** (bottom). *Hormiphora-Pleurobrachia* chimeras were viable and swam actively for up to two weeks (5 to 14 days of observation), exhibiting the normal behavioral repertoire of a cydippid ctenophore.

**Movie S6. A one-day-old *Pleurobrachia* chimera constantly spins around the axis drawn through the center, between two contributing animals**. We first recorded the chimeras’ behavior 20 to 28 hours after surgery (N=16 chimeras). About 50% of the chimeras lay on the bottom of the aquarium without moving, even though their cilia were continuously beating. The other half were significantly more active and swimming. However, their movements were restricted to constant spinning around the axis between the two contributing animals, without directional locomotion; they stayed in one place, whether near the surface or on the bottom of the aquarium. The tentacles were also uncoordinated and frequently tangled into a knot.

**Movie S7. The 2-day-old *Pleurobrachia* chimeras stop spinning constantly, remain properly oriented with their double mouths facing up, and have fully extended tentacles that are no longer entangled**.

Chimeras’ behavior 46 to 50 hours after surgery was markedly different (N=18). Constant spinning in one place stopped almost completely, with only a few short episodes of slow spinning. Most now floated near the surface, properly oriented in the water column, with their mouths facing up and tentacles pointing down. Chimeras showed directional swimming as a unitary organism. The tentacles became more elongated, and the branching tentilla also extended; they were no longer entangled or stuck together, even though each chimera had four tentacles. Small, spontaneous withdrawals of individual tentacles occurred, as in intact animals. Major defensive tentacle withdrawals occurred synchronously across all four chimeric tentacles – either spontaneously or after stimulation by the rod or a sudden vibration.

After 72 to 78 hours following surgery, chimeras’ behavior resembled that of intact single *Pleurobrachia* (N=18). They exhibited normal feeding/fishing behavior, fully extending all four tentacles and their tentilla to create a large fishing net and wait for prey. Tentacle movements were synchronized at that time – large withdrawal responses occurred simultaneously in all four tentacles, whether spontaneously or after stimulation (see Suppl Video 2). The chimeras began exhibiting vertical migrations, moving from the aquarium surface to the bottom and back. They also began moving in small circles with their mouths forward. This behavior is observed in intact single animals. Such directional swimming and vertical migrations do not occur in the early stages. Thus, at this stage, each chimera behaved as a single unitary organism.

**Movie S8. The 16-hour-old *Bolinopsis* chimeras demonstrated the same uncoordinated spinning around their central axis as one-day-old *Pleurobrachia* chimeras**.

**Movie S9. Three-day-old *Pleurobrachia* chimera shows feeding behavior**. At the end of the video, note how a small copepod runs into one tentacle on the right side (the chimera has four tentacles, while intact *Pleurobrachia* has only two), gets caught, and causes synchronous contraction of all tentacles.

